# Deciphering the synthetic route and apoptotic mechanisms of oxime ester (UAH-4): A potent ursolic acid derivative targeting colorectal cancer

**DOI:** 10.64898/2026.11.25.769152

**Authors:** Ekta Nehra, Manmeet Kour, Shashank Kumar Singh

## Abstract

The study aimed to synthesize a novel derivative of ursolic acid (UA) and evaluate its anticancer efficacy against Colorectal Cancer (CRC) cells, with a focus on elucidating its mechanism of action. The derivative, UAH-4, was synthesized through a multi-step chemical process and characterized using spectroscopic techniques. *In vitro* cytotoxicity of UAH-4 was assessed using the SRB assay, while its impact on colony formation, cell migration, Reactive Oxygen Species (ROS) generation, Mitochondrial Membrane Potential (MMP) loss, and nuclear morphology were evaluated. Western blotting was performed to investigate the induction of apoptosis by UAH-4.

UAH-4 exhibited significant cytotoxicity against various cancer cell lines, with a notable impact on the HCT-116 cancer cell line. The compound disrupted colony formation and inhibited cell migration, suggesting potential anti-metastatic effects. Mechanistic investigations revealed UAH-4-induced alterations in nuclear morphology, reactive oxygen species generation, loss of mitochondrial membrane potential, and apoptosis in HCT-116 cells. The study demonstrates the potent anticancer activity of UAH-4 against colorectal cancer cells through the induction of apoptosis. These findings suggest that UAH-4 holds promise as a therapeutic agent for CRC and warrants further investigation for its clinical potential in cancer therapy.

## Introduction

Cancer disrupts this delicate balance with its abnormal cell growth invading and overpowering healthy tissues. This malignant transformation is not just a battle within an individual but a profound challenge echoing through the fabric of life itself, reminding us of the intricate and sometimes unpredictable nature of existence. Understanding and combating cancer requires a deep exploration of our biological universe, harnessing the power of science to restore equilibrium and illuminate the path to healing.

Being a primary contributor to global mortality, cancer poses a serious threat to society, with about 10 million deaths in 2020 alone. Cancer is characterized by uncontrolled cellular division, which is not only restricted to a particular tissue or organ but can also spread to other locations through metastasis [1]. Among cancer types, colorectal cancer (CRC) stands as the third most common cancer worldwide and the second highest contributor to cancer-related deaths globally. In 2020, there were around 2 million newly diagnosed cases of CRC, resulting in an estimated 1 million deaths attributed to the disease. These figures accounted for 10.7% of all new cancer cases and 9.5% of global cancer-associated deaths. CRC primarily affects older individuals, with the majority of instances occurring in those aged 50 and older. By 2040, the global burden of colorectal cancer is predicted to rise significantly, reaching 3.2 million new cases annually, marking a 63% increase. In contrast, the corresponding annual mortality is expected to reach 1.6 million, reflecting a 73% increase [2]. Conventional methods for treating CRC have consistently included surgery, chemotherapy, radiotherapy, and immunotherapy [3]. However, potential side effects, the development of drug resistance, unsatisfying response rate, and limited efficacy in advanced stages constitute the primary challenges to the therapy [4]. Hence, it is crucial to note that there is a need for more effective and innovative strategies to enhance the clinical outcomes for individuals with CRC.

Natural products have gained immense interest in the field of drug discovery. Between 1946 and 2019, numerous newly sanctioned drugs consisted of natural small molecules [5]. Despite the compounds showcasing anticancer potential or distinctive structural advantages for exploring druggable modalities, the translation of potent natural molecules into drugs has proven to be a formidable challenge. This challenge stems from difficulties in isolation at ample, mechanistic comprehension, and pharmaceutical development. Consequently, major pharmaceutical companies worldwide have scaled back or entirely abandoned their pursuit of natural products for pharmaceutical research. Instead, they have predominantly turned to extensive libraries of chemically produced products. However, recent advancements in cancer therapy and advanced technologies have opened avenues to surmount obstacles in enhancing the efficiency of drug discovery [6]. Drawing inspiration from frameworks of natural compounds, structural alterations of natural compounds have become a significant focus in the field of drug development. Numerous secondary leads have arisen through modifications to the structure or semi-synthetic adjustments of natural products, and several of these have also successfully entered the market [7, 8].

Discovered in the 1920s, ursolic acid (UA), also known as 3-(β-hydroxy-urs-12-en-28-oic acid), is a widespread triterpene natural product characterized by functional groups such as a carboxylic moiety at position C28, an alkene at C12-C13, and a β-hydroxy function at position C3 [9, 10]. UA exhibits a range of intriguing pharmacological activities, encompassing anticancer, antimicrobial, anti-inflammatory, and antidiabetic properties [11–14]. Ursolic acid, a natural pentacyclic triterpenoid carboxylic acid, is abundantly found in a variety of medicinal plants, fruits, and herbs, including apples, rosemary, and holy basil. Known for its broad spectrum of pharmacological activities, ursolic acid exhibits anti-inflammatory, antioxidant, anticancer, and antimicrobial properties. Ursolic acid derivatives represent a promising area of research in anticancer therapy. By modifying the ursolic acid molecule, researchers aim to enhance its therapeutic properties, making these derivatives potent candidates for cancer treatment. Continued research and clinical trials are essential to fully understand their potential and translate these findings into effective cancer therapies.

The synthesis of these derivatives involves a range of chemical reactions, including esterification, amidation, alkylation, glycosylation, and oxidation. Each modification aims to enhance specific pharmacokinetic and pharmacodynamic properties, such as solubility, stability, and target specificity (15).

Regarding its anticancer attributes, research indicates that UA effectively influences various cellular components, including inflammatory cytokines, transcription factors, growth factor receptors, and numerous molecular targets. These mechanisms play pivotal roles in regulating different aspects of cancer cell lines [16, 17]. The anticancer efficacy of UA extends to diverse cancer types. The molecular targets of UA in cancer treatment encompass its impact on p53, Wnt/β-catenin, NF-κB, Ras, Tumor Necrosis Factor-Related Apoptosis-Inducing Ligand (TRAIL), and the Signal transducer and activator of transcription 3 (STAT3) signaling [18]. As per the Biopharmaceutical Classification System (BCS), UA falls into the class IV classification for drugs. It has restricted pharmacological effects arising from issues pertaining to water solubility and membrane permeability. Class IV drugs exhibit slow dissolution and restricted penetration against gastrointestinal mucosa, resulting in low oral bioavailability [19, 20]. In order to tackle such difficulties, researchers have explored innovative strategies to enhance the biopharmaceutical impact of UA, such as structural modification of underlying compounds or drugs composition. Therefore, in the present study novel derivative of UA was synthesized and further screened for anticancer activity.

## Material and Methods

### Materials

Chemicals and solvents used were of research-grade, procured from Sigma-Aldrich, HiMedia, Gibco by Life Technologies, and TCI chemicals. ^1^H NMR spectra were acquired using Brucker-Advance DPX FT-NMR (400 and 500 MHz) instruments, whereas ^13^C NMR spectra were obtained at 100 MHz in CDCl_3_ and CD_3_OD solvents. Chemical shifts for protons are expressed in parts per million (ppm) compared to tetramethyl silane (TMS), serving as an internal standard. High-resolution mass spectra were acquired using an Agilent 6540 (Q-TOF) in electrospray ionization (ESI MS) mode. Thin layer chromatography (TLC) was conducted on silica gel 60 GF254 plates (0.25 mm thickness, Merck), with spot visualization under UV light (254 nm and 366 nm), and anisaldehyde reagent was utilized as the developing agent.

### Preparation of keto-ursolic acid

The solution of ursolic acid (5 g, 10.96 mmol) in dichloromethane (DCM) received an incremental addition of a solution of pyridinium chlorochromate (PCC) (3.54 g, 16 mmol) until dark coloration appeared and the resulting mixture was stirred for 2h at room temperature (RT). TLC analysis was performed for the indication of the product formation. The mixture was subsequently passed through a celite pad, and the resulting filtrate was then concentrated using a rotary evaporator. Furthermore, the crude residue was subjected to purification by column chromatography (silica gel), employing a blend of ethyl acetate and hexane (1:13) as the eluent. This process yielded the targeted compound, keto-ursolic acid, in the form of a white solid, with a yield of 3 grams, constituting 60%.

### Preparation of oxime

Keto-ursolic acid (2.0 g, 4.41 mmol) was dissolved in a mix of ethanol and water (20 mL, 1:1 ratio), tailed by the addition of NH_2_OH.HCl (459 mg, 6.60 mmol) and CH_3_COONa (722 mg, 8.81 mmol). The resulting mix was then refluxed for 5 hours. Analysis using TLC confirmed the formation of the product. Subsequently, the mixture was concentrated under vacuum, and the resulting unrefined residue was dissolved in ethyl acetate and rinsed with water. The organic layer was then dried with anhydrous Na_2_SO_4_, filtered, and concentrated (vacuum). The crude residue was subjected to recrystallization using ethanol, yielding the desired oxime compound (1.96 g, 95% yield, white solid).

### Preparation of oxime ester

The obtained oxime (100 mg, 0.21 mmol) was dissolved in 5.0 mL of CH_2_Cl_2_, to which acid (0.256 mmol), EDC (39.7 mg, 0.25 mmol), and DMAP (26.0 mg, 0.22 mmol) were mixed. The resulting mixture was then agitated at RT for a duration of six hours. Subsequently, the mixture was concentrated under a vacuum, and the crude residue was dissolved in EtOAc and subjected to washing with 1N HCl, saturated NaHCO3(_aq_), and H_2_O. The organic layer was then dried over anhydrous Na_2_SO_4_, filtered, and concentrated under vacuum. The unrefined residue underwent purification through column chromatography (silica gel) using EtOAc:Hexane as the eluent, yielding the desired product, oxime ester, in a yield ranging from 68% to 75%.

### Cell culture

Cells were grown with the help of complete cell culture media (DMEM and RPMI-1640) augmented with all the required components essential for the growth and survival of the cells. A cocktail of penicillin-streptomycin solution was also added to the media. Cells were grown in a monolayer inside T75 tissue culture flasks maintained in a CO_2_ incubator with temperature, CO_2_, and humidity set at 37°C, 5%, and 95%, respectively. Furthermore, trypsinization of the monolayer was periodically done at a semi-confluent state (nearly 60%) to obtain single-cell suspension for subculture or experimental purposes.

### *In vitro* cytotoxicity and IC_50_

For the cytotoxicity study of UAH-4 against colorectal (HCT-116), human embryonic kidney (HEK-292), lung (A549), breast (MCF-7), pancreas (MIA PaCa-2), and prostate (PC-3) human cancer cell lines, an SRB assay was employed [20, 21]. Cells were first seeded (100 µl/well) at favorable density in 96 well sterile plates (flat bottom) and incubated for about 24 h. An inoculum density of about 6000-7500 cells per well was used to preliminary screen test compound against HCT-116, PC-3, MCF-7, A549, HEK-292, and MIA PaCa-2 cell lines. Next, the cells were treated with various concentrations of UAH-4, followed by another incubation period of about 48 h. Afterward, cells were immobilized at 4°C by treating them with chilled trichloroacetic acid (50%) for one hour. Following this, the plates were rinsed with distilled water (3x) and dried at RT, to which 100 µl of dye (SRB, 0.4%) was added. After 30 mins of adding the dye, the plates were washed (3x) with the help of 1% glacial acetic acid and eventually dried. Following the next step, 100 µl of buffer (10 mM tris hydroxymethyl aminomethane, pH 10.5) was added to the wells to solubilize the bound dye. Subsequently, the plates were shaken for about 2 minutes, and the optical density of each well was obtained by recording the absorbance (540nm, Tecan plate reader). For IC_50_ calculation, Graph Pad Prism was used, whereas growth inhibition in terms of percentage was determined.

### Colony formation assay

To assess the clonogenic potential [23], a 48-hour treatment of HCT-116 cells, initially seeded at a bulk of 1 × 10^5^ cells/well, was done at various concentrations of UAH-4. Following the treatment, the cells were detached using trypsin and subsequently seeded into a sterile 6-well plate at a density of 1000 cells per well. The cells were grown for a period of about 14 days, with media replacement done on alternate days. The resulting colonies or clusters of cells were then rinsed (PBS), immobilized (1ml, 4% paraformaldehyde), and afterward incubated with staining dye (0.5%, crystal violet) for 30 minutes. After removing the excess dye, imaging was done. Survival fraction was seen by the comparison of colonies, quantity wise in treatment as well as in the control group.

### Cell migration assay

In order to evaluate the cell migration, HCT-116 cells were grown in a 6-well sterile cell culture plate at a concentration of 2 × 10^5^ cells per ml until reaching full confluence (monolayer formation). With the help of a 10 μL pipette tip, scratches were made on the cell monolayers. Cells were then splashed with cold PBS for the elimination of any debris. Next, with fresh medium, the wells were imaged under a microscope at the 0-hour time point. Following this, the cells were treated with different amounts of UAH-4 for 48 hours, and the imaging was done once again. The % of cell migration in treated cells was calculated in comparison to the control cells.

### Reactive Oxygen Species (ROS) detection

Using DCFH-DA dye, the generation of ROS was estimated. With a seeding density of 1 × 10^5^ cells/well, HCT-116 cells were pipetted in a 6-well sterile cell culture plate. Following a 24-hour incubation period, cells underwent treatment with varying concentrations of UAH-4. The plate was then left in the incubator for another 48 h. Subsequently, cells in a positive control chamber were rinsed (PBS) and treated with H_2_O_2_ (0.05%) for about 10 mins. Then, cells in each well were washed (PBS) and incubated with the dye (DCFH-DA, 10 μM) for 30 min in the darkness. The dye in each well was then aspirated, cells were washed three times (PBS), and finally, incomplete media was poured to each well. The visualization was done at 40x using a fluorescence microscope (Olympus IX70) for ROS estimation.

### Determination of Mitochondrial Membrane Potential loss

MMP (ΔΨm) changes were estimated by visualization of rhodamine-123 (R-123) stained cells. After the seeding of HCT-116 cells (1 × 10^5^ cells/well), treatment was given with different concentrations of UAH-4 and kept in the incubator for 48 h. Following the incubation period, cells were splashed (PBS), stained with R-123 (0.2 mM), and incubated for another 30 min. Subsequently, cells were again washed with PBS and visualized under a fluorescence microscope (Olympus 1X70) after adding incomplete media.

### Nuclear morphology analysis by DAPI staining

DAPI staining [23] is generally used for the determination of nuclear morphology. A seeding density of 1 × 10^5^ cells/well was used. HCT-116 cells were initially cultured in sterile 6 well plates for about 24 hours. Subsequently, they underwent treatment with UAH-4 and were then incubated for an additional 48 hours. Cells were then given chilled PBS (pH 7.2) wash, fixed using 4% paraformaldehyde (15 min), rewashed with PBS & Triton-X (0.25%), and later marked with the help of DAPI (1 µg/ml, 15 min). Lastly, cells were rinsed with PBS, and to each well, fresh PBS was added before visualizing under a fluorescence microscope [24]. The assay was performed to observe any formation of apoptotic bodies and alteration in nuclear morphology.

### Western Blotting

For western blotting, HCT-116 cells were plated in 60mm tissue culture dishes at a platting mass of 5 × 10^5^ cells/ml. The cells were subsequently exposed to varying doses of UAH-4 for approximately 48 hours. Afterward, the cells were washed, scraped, and collected for the preparation of cell lysate. RIPA buffer (containing protease cocktail inhibitor, NaF, and PMSF) was then employed. Afterward, the cells were centrifuged (8000 rpm, 20 min, 4°C), and the resultant supernatant was utilized for the estimation of various proteins. The cell lysates were combined with loading buffer and heated to 95°C for 5 minutes, mixed with Laemmli sample buffer and subjected to SDS-PAGE (70V, 2h), transferred onto a polyvinylidene fluoride (PVDF) membrane. To prevent nonspecific binding, BSA (5%) was included in a TBST solution and incubated for 1 hour at RT. Subsequently, the blots were probed with primary antibodies for 12-16 hours, followed by three washes with TBST with a 5-minute interval in between. The blots were subjected to incubation with HRP (horseradish peroxidase)-conjugated secondary antibodies specific to mouse/rabbit for one hour (RT), followed by three washes with TBST. Signal detection was accomplished using an ECL plus Chemiluminescence kit and captured using Chemodoc. The captured bands were analyzed using ImageJ software. Following the blocking step, the membrane was allowed to incubate with primary antibodies targeting Bax, Bcl-2, cytochrome-c, PARP, caspase-3, and β-actin. The dilution of primary antibodies was done at a ratio of 1:1000.

### Statistical analysis

Data is reported as mean with standard deviation (SD). Analytical methods were used to analyze the data (students’ t-test and ANOVA). Graph Pad Prism was utilized for calculating IC_50_ values and conducting linear regression analysis. A P-value below 0.05 designates a statistically significant distinction.

## Result and Discussion

### Chemistry

The active derivatives of ursolic acid were meticulously characterized using various analytical techniques to ensure their structural integrity and purity. Nuclear Magnetic Resonance (NMR) spectroscopy was employed as the primary method for structural elucidation, providing detailed insights into the molecular framework of each derivative. High-resolution ^1H and ^13C NMR spectra were obtained, revealing the chemical environments and connectivity of hydrogen and carbon atoms within the molecules. Figure 1 demonstrates the structures of ursolic acid and active hits namely UAH-1, UAH-2, UAH-3, UAH-4, UAH-5, UAH-6 and UAH-7. The data confirmed the expected modifications in the ursolic acid structure, and additional characterization methods such as mass spectrometry and infrared spectroscopy complemented the NMR findings. These comprehensive analyses validated the successful synthesis and structural fidelity of the seven derivatives, establishing a robust foundation for subsequent biological evaluations.

**Figure 1:**
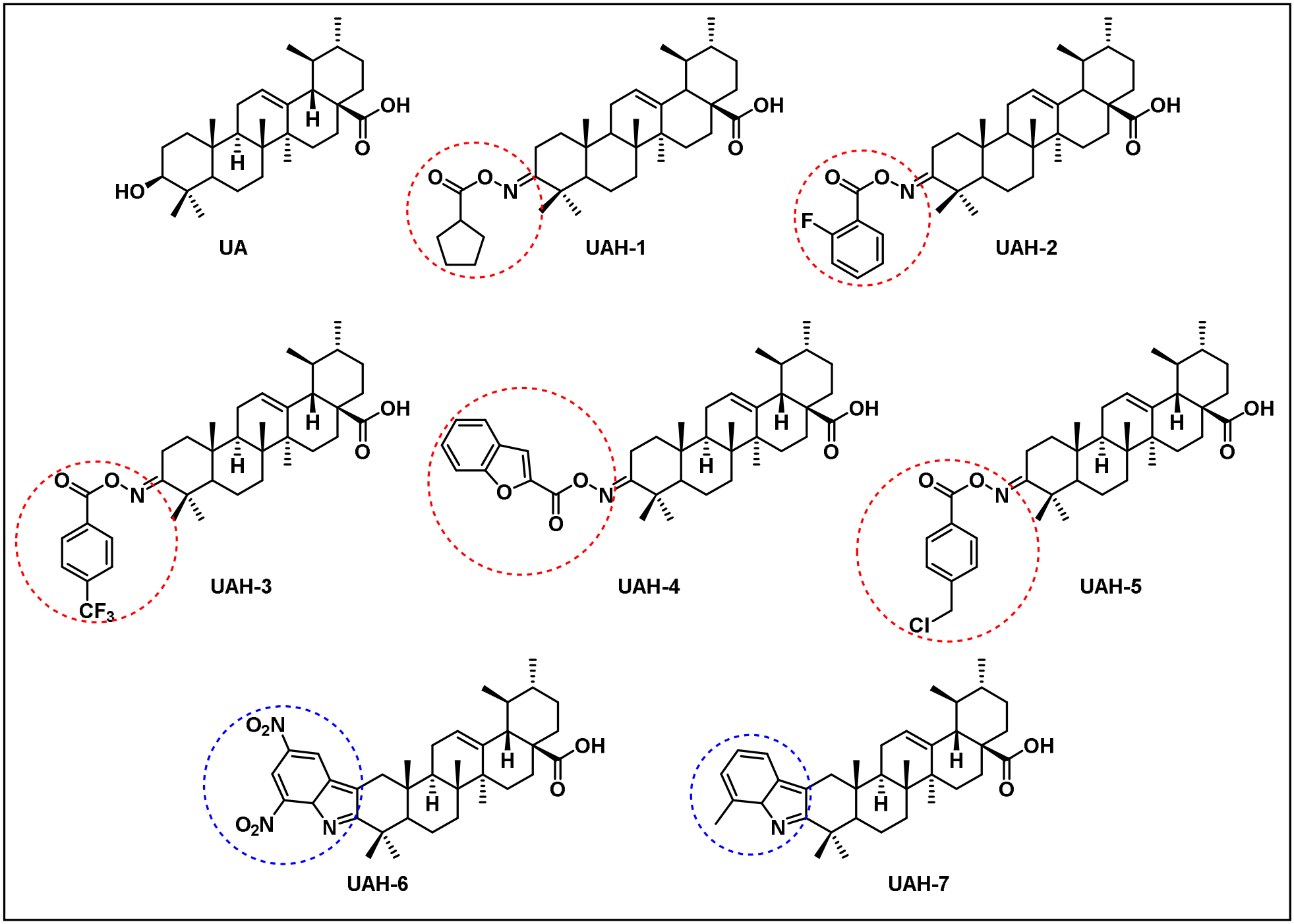
The figure illustrates the chemical structures of UA, UAH-1, UAH-2, UAH-3, UAH-4, UAH-5, UAH-6 and UAH-7

#### 3.1.1. Physical and spectroscopic data

##### Ursolic acid

Compound UA was purified by column chromatography on silica gel (Eluent: acetone/Hexane = 12/88), 11.3 g; white solid. [M+H]^+^ m/z at 457.32. **^1^H NMR (400 MHz, CDCl_3_ & MeOD)** δ 5.15 (t, *J* = 3.3 Hz, 1H), 3.08 (dd, *J* = 10.7, 5.2 Hz, 1H), 2.11 (d, *J* = 11.3 Hz, 1H), 1.92 (dd, *J* = 13.2, 3.8 Hz, 1H), 1.81 (m, 3H), 1.59 (dd, *J* = 7.1, 3.4 Hz, 2H), 1.55 (d, *J* = 4.0 Hz, 2H), 1.49 (m, 3H), 1.44 (d, *J* = 7.7 Hz, 2H), 1.40 (s, 1H), 1.25 (dt, *J* = 23.1, 16.7 Hz, 5H), 1.02 (s, 3H), 0.95 (dd, *J* = 17.5, 8.7 Hz, 2H), 0.90 – 0.84 (m, 9H), 0.79 (d, *J* = 6.4 Hz, 3H), 0.73 (d, *J* = 12.4 Hz, 3H), 0.69 (s, 3H). **^13^C NMR (101 MHz, CDCl_3_ & MeOD)** δ 180.4, 138.2, 125.5, 78.5, 55.4, 52.9, 42.0, 39.4, 39.0 (2C), 38.7, 38.6, 36.8 (2C), 33.0, 30.5, 27.9, 27.7, 26.6, 24.1, 23.1, 20.6, 18.2, 16.6 (2C), 15.3, 15.0.

###### UAH-1

^1^H NMR (400 MHz, CDCl_3_) δ 5.26 (d, J = 13.9 Hz, 1H), 2.99 – 2.79 (m, 2H), 2.32 (ddd, J = 15.3, 12.2, 6.0 Hz, 1H), 2.22 – 2.13 (m, 1H), 2.06 – 1.99 (m, 1H), 1.98 – 1.94 (m, 1H), 1.91 (d, J = 5.7 Hz, 4H), 1.88 (d, J = 7.3 Hz, 2H), 1.74 (d, J = 3.7 Hz, 2H), 1.70 (d, J = 12.5 Hz, 2H), 1.67 – 1.63 (m, 1H), 1.63 – 1.60 (m, 1H), 1.59 (d, J = 4.5 Hz, 2H), 1.56 (d, J = 7.4 Hz, 2H), 1.53 (d, J = 5.1 Hz, 1H), 1.50 (d, J = 3.2 Hz, 1H), 1.42 (d, J = 5.8 Hz, 1H), 1.38 (d, J = 4.6 Hz, 1H), 1.33 (d, J = 9.5 Hz, 2H), 1.26 (d, J = 4.1 Hz, 3H), 1.21 (s, 1H), 1.15 (d, J = 5.1 Hz, 1H), 1.12 (s, 3H), 1.05 (d, J = 10.3 Hz, 6H), 0.95 – 0.92 (m, 3H), 0.91 – 0.88 (m, 1H), 0.88 (s, 1H), 0.87 – 0.83 (m, 3H), 0.82 (d, J = 7.0 Hz, 3H). ^13^C NMR (101 MHz, CDCl_3_) δ 185.1, 176.41, 176.11, 139.55, 126.93, 57.19, 54.02, 49.42, 48.49, 44.16, 43.48, 42.76, 40.98, 40.8, 38.38, 38.2, 34.03, 32.02, 31.5, 29.38, 28.63, 27.24, 25.47, 24.9, 24.52, 22.53, 20.92, 20.36, 18.4, 16.7.

###### UAH-2

^1^H NMR (400 MHz, CDCl_3_) δ 8.00 (t, J = 7.4 Hz, 1H), 7.54 (dd, J = 12.3, 6.5 Hz, 1H), 7.25 (dd, J = 12.7, 4.9 Hz, 1H), 7.18 – 7.11 (m, 1H), 5.34 (d, J = 20.0 Hz, 1H), 3.09 (dd, J = 10.9, 4.4 Hz, 1H), 2.51 – 2.42 (m, 1H), 2.32 – 2.24 (m, 1H), 2.24 – 2.17 (m, 1H), 2.09 – 1.99 (m, 1H), 1.95 (d, J = 6.5 Hz, 3H), 1.82 (d, J = 14.2 Hz, 2H), 1.69 (d, J = 6.3 Hz, 2H), 1.65 (s, 1H), 1.61 (s, 3H), 1.57 (s, 1H), 1.55 (s, 1H), 1.50 (d, J = 7.7 Hz, 1H), 1.44 (d, J = 8.6 Hz, 1H), 1.41 (d, J = 7.7 Hz, 1H), 1.35 (s, 3H), 1.26 (s, 2H), 1.21 (s, 4H), 1.15 (d, J = 2.8 Hz, 2H), 1.08 (d, J = 10.0 Hz, 6H), 1.00 (d, J = 6.0 Hz, 1H), 0.96 (s, 3H), 0.86 (dd, J = 9.7, 6.1 Hz, 6H). ^13^C NMR (101 MHz, CDCl_3_) δ 178.1, 177.6, 173.9, 164.3, 161.7, 139.4, 135.8 (d, J = 8.7 Hz), 133.8, 127.3, 125.6, 119.7 (d, J = 11.3 Hz), 118.4, 118.2, 57.3, 54.1, 51.2, 48.5, 43.7, 42.9, 41.1, 40.5, 38.4, 37.0, 34.2, 32.0, 31.1, 29.3, 28.7, 25.0 (t, J = 52.1 Hz), 24.6, 24.2, 22.5, 21.5, 20.4, 18.8, 18.4, 16.7.

###### UAH-3

^1^H NMR (400 MHz, CDCl_3_) δ 8.16 (d, J = 8.1 Hz, 2H), 7.73 (d, J = 8.3 Hz, 2H), 5.31 (s, 1H), 3.03 (dt, J = 15.0, 4.8 Hz, 1H), 2.48 (ddd, J = 15.4, 12.2, 6.0 Hz, 1H), 2.21 (d, J = 11.2 Hz, 1H), 2.03 (s, 2H), 1.94 (t, J = 10.0 Hz, 2H), 1.89 – 1.79 (m, 2H), 1.67 (s, 3H), 1.65 – 1.61 (m, 2H), 1.59 – 1.53 (m, 3H), 1.50 (d, J = 7.6 Hz, 2H), 1.45 (s, 1H), 1.41 – 1.39 (m, 1H), 1.35 (s, 3H), 1.25 (s, 3H), 1.21 (s, 3H), 1.19 (s, 1H), 1.14 (s, 1H), 1.08 (d, J = 5.9 Hz, 6H), 0.96 (s, 3H), 0.89 – 0.85 (m, 7H). ^13^C NMR (101 MHz, CDCl_3_) δ 176.9, 172.6, 163.1, 137.95, 135.2, 134.7, 133.0, 129.9, 125.8, 125.6, 125.6 (q, J = 3.8 Hz), 125.5, 125.5, 125.0, 124.9, 122.2, 55.8, 52.6, 49.8, 47.1, 42.3, 41.7, 39.7, 39.06-38.9 (m), 37.0, 35.6, 32.7, 32.2, 31.9, 30.5, 29.7, 27.8, 27.2, 26.4, 24.2, 23.3 (d, J = 16.6 Hz), 22.7, 21.1, 20.0, 18.9, 17.3, 17.0, 15.3, 14.2.

###### UAH-4

Compound was purified by column chromatography on silica gel (Eluent: EtOAc/Hexane = 1/9), 47 mg, 71%; white solid. [M+H]^+^ m/z at 622.02. ^1^H NMR (400 MHz, CDCl_3_) δ 8.04 (d, J = 8.1 Hz, 2H), 7.48 (d, J = 8.1 Hz, 2H), 5.27 (d, J = 14.0 Hz, 1H), 4.62 (s, 2H), 3.03 (d, J = 14.9 Hz, 1H), 2.51 – 2.41 (m, 1H), 2.19 (d, J = 11.1 Hz, 1H), 2.02 (s, 1H), 1.94 (s, 1H), 1.89 (d, J = 8.7 Hz, 1H), 1.82 (d, J = 13.1 Hz, 2H), 1.70 (d, J = 11.2 Hz, 2H), 1.66 (s, 1H), 1.63 (d, J = 5.0 Hz, 1H), 1.60 (s, 1H), 1.51 (d, J = 13.8 Hz, 2H), 1.42 (s, 1H), 1.35 (s, 3H), 1.29 (d, J = 4.3 Hz, 1H), 1.25 (s, 2H), 1.20 (s, 2H), 1.20 (s, 3H), 1.13 (s, 1H), 1.08 (s, 6H), 1.01 – 0.97 (m, 1H), 0.96 – 0.92 (m, 3H), 0.90 (s, 1H), 0.85 (d, J = 6.3 Hz, 3H), 0.81 (d, J = 8.3 Hz, 3H). ^13^C NMR (101 MHz, CDCl_3_) δ 183.4, 176.4, 163.7, 142.4, 138.2, 129.9, 129.7, 128.6, 125.5, 55.8, 52.6, 48.0, 47.1, 45.3, 42.1, 41.6, 39.6, 39.0, 38.9, 38.8, 37.0, 36.7, 32.6, 30.6, 29.7, 28.0, 27.4, 24.1, 23.6, 23.4, 23.2, 21.1, 20.0, 19.0, 17.6, 17.0, 15.3.

###### UAH-5

Compound was purified by column chromatography on silica gel (Eluent: EtOAc/Hexane = 2/8), 48 mg, 74%; white solid. [M+H]^+^ m/z at 614.18. ^1^H NMR (400 MHz, CDCl_3_) δ 7.69 (d, J = 7.9 Hz, 1H), 7.62 – 7.57 (m, 2H), 7.46 (t, J = 7.8 Hz, 1H), 7.31 (t, J = 7.5 Hz, 1H), 3.10 (dt, J = 8.9, 4.8 Hz, 1H), 2.49 (ddd, J = 15.2, 12.1, 5.9 Hz, 1H), 2.19 (d, J = 11.3 Hz, 1H), 2.03 – 2.00 (m, 1H), 1.98 (s, 1H), 1.96 – 1.93 (m, 1H), 1.92 – 1.88 (m, 1H), 1.87 (d, J = 4.0 Hz, 1H), 1.83 (dd, J = 8.2, 4.3 Hz, 1H), 1.75 – 1.67 (m, 2H), 1.65 (dd, J = 11.0, 5.7 Hz, 2H), 1.60 (dd, J = 12.7, 6.1 Hz, 2H), 1.52 (d, J = 13.1 Hz, 2H), 1.41 (dd, J = 20.7, 9.5 Hz, 2H), 1.35 (s, 3H), 1.26 (d, J = 6.1 Hz, 1H), 1.20 (s, 3H), 1.13 (s, 1H), 1.08 (d, J = 3.8 Hz, 6H), 0.96 – 0.92 (m, 3H), 0.86 (t, J = 6.7 Hz, 3H), 0.81 (d, J = 8.4 Hz, 3H). ^13^C NMR (101 MHz, CDCl_3_) δ 183.8, 176.8, 157.5, 155.8, 144.6, 138.1, 127.7, 126.9, 125.5, 123.8, 122.8, 114.1, 112.4, 55.8, 52.5, 48.0, 47.1, 42.0, 41.7, 39.5, 39.1, 37.0, 36.7, 32.6, 30.6, 27.9, 27.2, 24.0, 23.5, 23.2, 21.2, 20.0, 18.9, 17.0, 15.4.

###### UAH-6

Compound was purified by column chromatography on silica gel (Eluent: EtOAc/Hexane = 1/9), 57 mg, 82%; Yellow solid. [M+H]^+^ m/z at 6…. ^1^H NMR (400 MHz, CDCl_3_) δ 11.09 (s, 1H), 9.05 (d, J = 2.6 Hz, 1H), 8.22 (dd, J = 9.6, 2.5 Hz, 1H), 7.87 (d, J = 9.6 Hz, 1H), 5.22 (dd, J = 10.0, 6.5 Hz, 1H), 2.55 (ddd, J = 16.1, 6.0, 3.3 Hz, 1H), 2.48 – 2.35 (m, 1H), 2.13 (t, J = 11.9 Hz, 1H), 2.01 – 1.93 (m, 1H), 1.94 – 1.88 (m, 2H), 1.89 – 1.79 (m, 2H), 1.62 (dd, J = 16.4, 7.4 Hz, 3H), 1.57 – 1.49 (m, 3H), 1.46 (d, J = 13.5 Hz, 3H), 1.36 (dd, J = 19.9, 13.6 Hz, 3H), 1.24 (s, 3H), 1.19 (s, 6H), 1.14 (s, 1H), 1.10 (s, 3H), 1.07 (s, 1H), 1.02 (s, 3H), 0.98 (s, 3H), 0.88 (d, J = 6.1 Hz, 3H), 0.83 (d, J = 2.9 Hz, 1H), 0.81 (d, J = 3.6 Hz, 2H), 0.78 (s, 3H). ^13^C NMR (101 MHz, CDCl_3_) δ 182.8, 167.0, 145.6, 138.2, 137.6, 130.0, 125.6, 123.6, 116.5, 77.3, 77.0, 76.7, 55.4, 52.7, 48.0, 46.7, 42.2, 39.6, 39.1, 38.8, 38.2, 36.8, 32.6, 30.6, 29.0, 28.0, 24.2, 23.5, 21.1, 14.9.

##### ^1^H NMR (400 MHz, CDCl_3_

###### UAH-7

Compound was purified by column chromatography on silica gel (Eluent: EtOAc/Hexane = 1/9), 41 mg, 67%; white solid. [M+H]^+^ m/z at 542.5. **^1^H NMR (400 MHz, CDCl_3_)** δ 7.55 (d, *J* = 7.5 Hz, 1H), 7.30 (t, *J* = 6.2 Hz, 1H), 7.02 (t, *J* = 7.4 Hz, 1H), 6.95 (d, *J* = 7.1 Hz, 1H), 5.42 (dt, *J* = 10.6, 3.4 Hz, 1H), 2.81 (dd, *J* = 14.9, 12.3 Hz, 1H), 2.51 (s, 3H), 2.30 (d, *J* = 10.7 Hz, 1H), 2.27 – 2.21 (m, 1H), 2.20 – 2.12 (m, 2H), 2.06 (dd, *J* = 13.2, 3.7 Hz, 1H), 2.02 – 1.93 (m, 1H), 1.88 – 1.84 (m, 1H), 1.82 (s, 1H), 1.79 – 1.73 (m, 2H), 1.71 (t, *J* = 8.6 Hz, 1H), 1.69 – 1.62 (m, 2H), 1.60 (d, *J* = 12.3 Hz, 1H), 1.57 – 1.53 (m, 1H), 1.50 (d, *J* = 6.8 Hz, 1H), 1.47 – 1.44 (m, 2H), 1.34 (s, 3H), 1.30 (s, 3H), 1.23 (s, 3H), 1.17 (s, 2H), 1.01 – 0.98 (m, 6H), 0.95 (d, *J* = 6.2 Hz, 3H), 0.91 (d, *J* = 7.3 Hz, 3H). **^13^C NMR (101 MHz, CDCl_3_)** δ 184.3, 143.3, 140.5, 137.8, 135.5, 127.7, 126.2, 122.9, 121.8, 119.5, 119.2, 115.7, 107.5, 53.3, 52.7, 48.1, 46.7, 46.3, 42.1, 41.8, 39.5, 39.2, 38.8, 38.1, 34.0, 33.1, 31.0, 30.7, 29.7, 25.8, 23.7, 21.2, 19.2, 17.2, 15.6.

#### 3.1.2 Synthesis scheme of UAH-4

An oxime ester (UAH-4) of ursolic acid was synthesized. Figure 2 demonstrates the synthetic process of the desired derivative of ursolic acid. PCC served as the primary oxidant in the conversion of triterpenoids, yielding a 60 % yield [25]. Following the oxidation of ursolic acid, the synthesis of its oxime ester involved sequential reactions.

**Figure 2:**
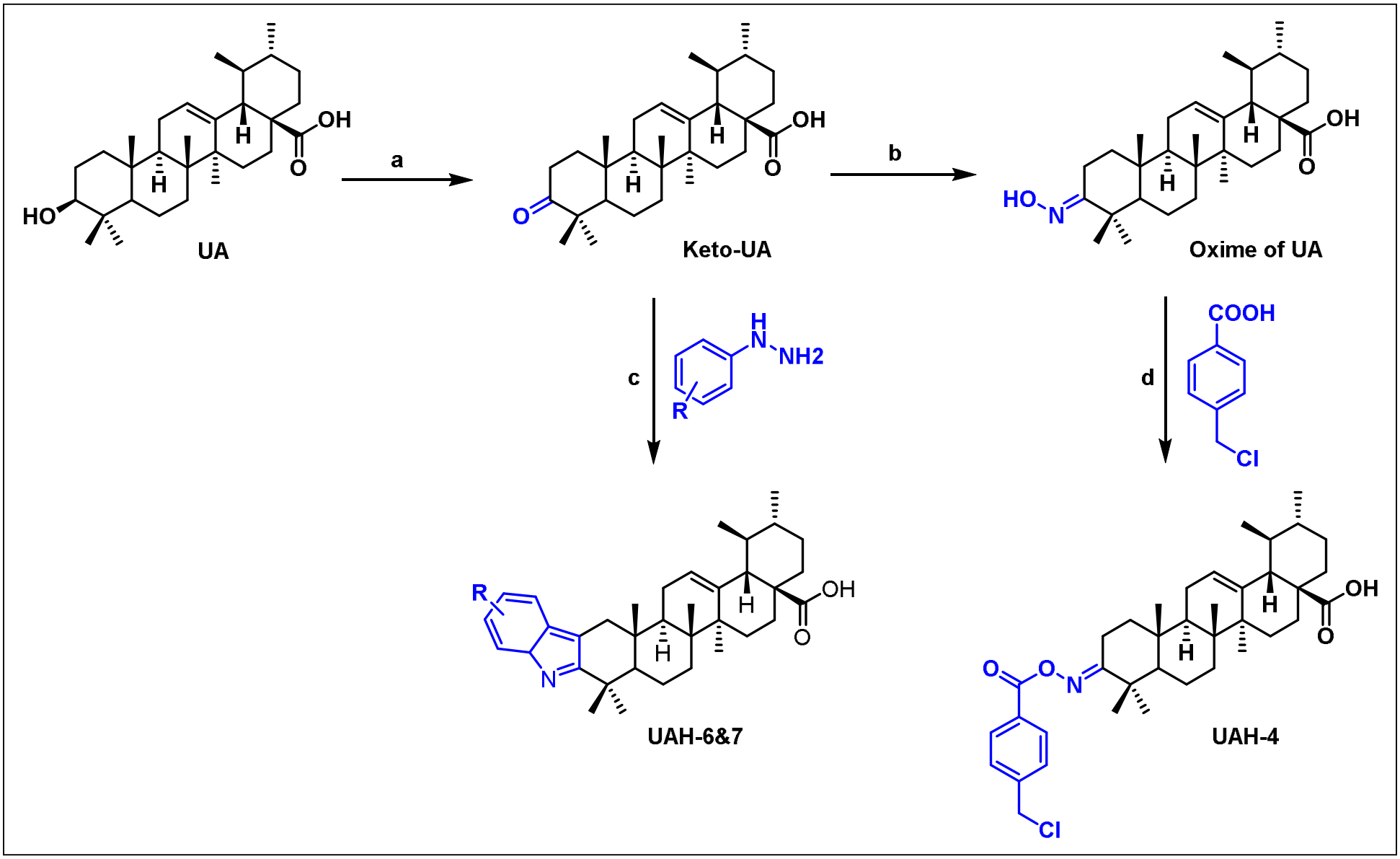
The figure illustrates the reagents, conditions, chemical structures, and yields of the compound involved in the synthesis of UAH-4. Reagents and conditions: a) PCC, DCM, RT, 2 h, 60% b) NH_2_OH, CH_3_COONa, EtOH:Water (1:1), reflux, 5 h, 90-95% c) EtOH, CH_3_COOH, reflux, 5 h d) EDC, DMAP, DCM, RT, 6 h, 70-75%.

Initially, ursolic acid underwent oxidation to yield a ketone intermediate. Subsequently, the ketone intermediate was converted into an oxime through a reaction with hydroxylamine hydrochloride (NH_2_OH·HCl) and sodium acetate in an ethanol/water solvent mixture. Finally, the oxime was further transformed into the oxime ester using acid, EDC, and DMAP in dichloromethane in 68% yield [26]. The synthesized compounds were purified by silica gel column chromatography and crystallization. The derivatives were characterized based on mass, ^1^H, and ^13^C-NMR spectroscopy (supplementary data, S1-S).

##### Biology

###### *In vitro* Cytotoxicity of UAH-4

In order to evaluate the anticancer potency of the semi synthesized derivatives of UA, the primary anticancer screening was done at 10 µM of concentration against different human cancer cell lines (HCT-116, MCF-7, A549, PC-3 and MIAPaCa-2) using SRB assay (Figure 3). Then these active compounds were again screened at five different concentrations (1, 5, 10, 15 and 20 µM) using cytotoxicity assay and the data is represented in the form of IC_50_ against HCT-116, PC-3, MCF-7, A549, MDA-MB-231 and MIAPaCa-2 human cancer cell lines (Table 1). Among the active compounds, UAH-4 was chosen amongst the series of active compounds for further anticancer screening against colorectal HCT-116 cell lines due to its promising preliminary results. In order to evaluate the anticancer potency of the synthesized derivative of UA, screening of UAH-4 (oxime ester) was done at five different concentrations (1, 5, 10, 15 and 20 µM) in the form of *in vitro* cytotoxicity against HCT-116, PC-3, MCF-7, A549, HEK-292 and MIA PaCa-2 human cancer cell lines, with the data represented as percent growth inhibition (Figure 2A). UAH-4 demonstrated more than 50% growth inhibitory activity against all the tested cell lines with significantly better inhibition activity of 95.22±1.61 % and 91.23±0.79 % against HCT-116 and A549, respectively.

**Figure 3:**
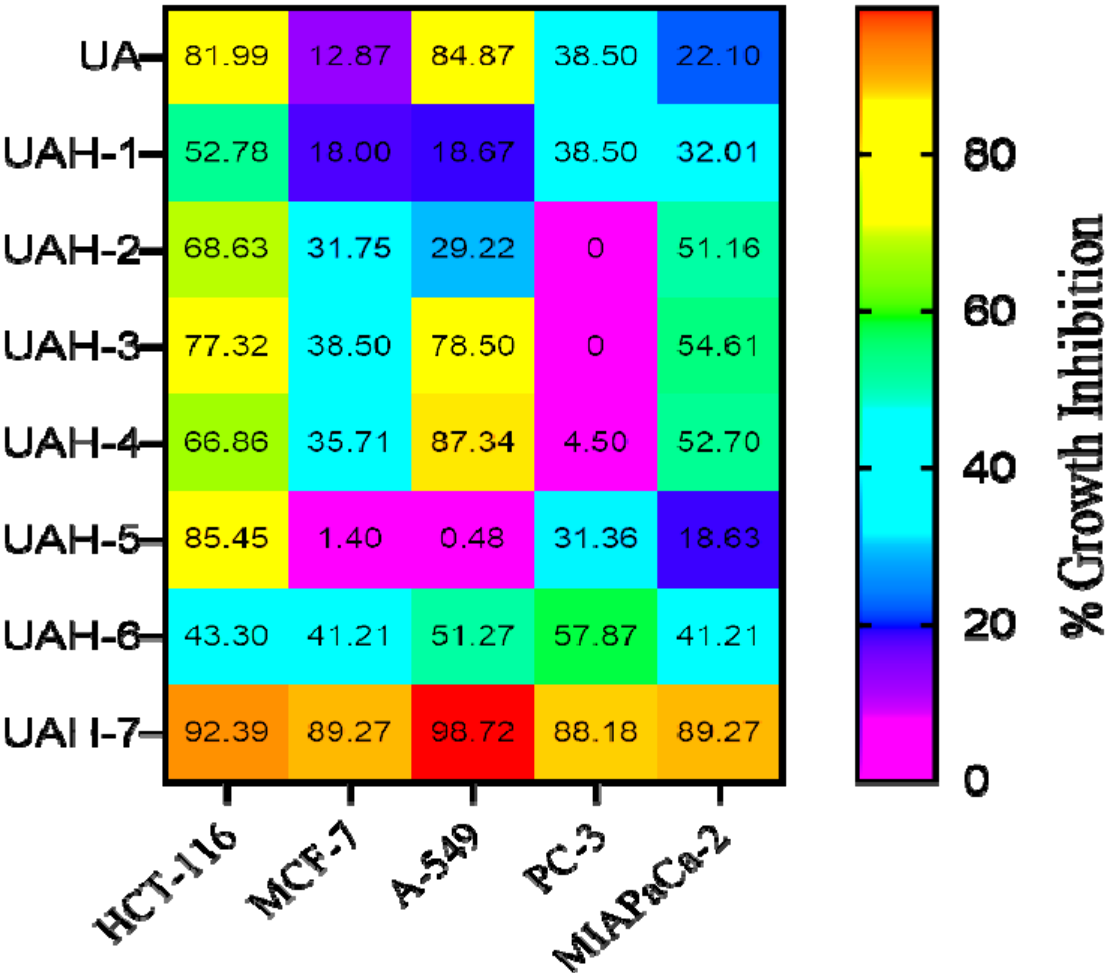
The data here represented in form of heat map is the % growth inhibition of Ursolic acid and derivatives at 10μM concentration against human cancer cell lines HCT-116, MCF-7, A549, PC-3 and MIAPaCa-2.

**Table 1:** IC_50_ of Ursolic acid and its derivatives (UAH-1, UAH-2, UAH-3, UAH-4, UAH-5, UAH-6 and UAH-7)

| **Cancer Cells** | **Compounds** |  |  |  |  |  |  |  |
|  | **UA** | **UAH-1** | **UAH-2** | **UAH-3** | **UAH-4** | **UAH-5** | **UAH-6** | **UAH-7** |
|---|---|---|---|---|---|---|---|---|
| **MCF-7** | 4.9±1.2 | - | 15±3.6 | 23±2.9 | 11±2.7 | 21.3±2.2 | 23.4±3 | 4.1±1.3 |
| **A549** | 2.8±.8 | 13.9±2.7 | 12±2.6 | 21.7±3.1 | 4.9±1.3 | 13.2±2.3 | - | 0.6±0.2 |
| **HCT-116** | 8.2±2.2 | 18.9±1.9 | 16.1±4.1 | 19.06±2.2 | 3.1±1.5 | 20.8±2.6 | 18.9±2.1 | 8.1±1.2 |
| **MIAPaCa-2** | 4.9±1.4 | - | 12.2±3.1 | 23±3.6 | 19±3.9 | 18.4±2.8 | 20.6±2.4 | 4.9±1.4 |
| **PC3** | 11.2±3.1 | - | 10.5±2.2 | 17±2.4 | 14±2.9 | 16.5±2.4 | - | 9.1±2.4 |
| **MDA-MB-231** | 12±2.6 | - | 19.5 | 23.8±2.5 | 20.8±1 | 22±2.1 | 14.4±1.4 | 16.4±2.2 |

Against the aforesaid cell lines, IC_50_ values for UAH-4 were also calculated (Figure 4B). IC_50_ stands as the most extensively employed and instructive metric for assessing a drug’s effectiveness. It signifies the quantity of drug required to impede a biological process by half, offering a measure of the drug potency in pharmacological investigations (21). It was found that UAH-4 had the highest and the lowest IC_50_ values of 19±1.25µM and 3.1±0.16µM for MIA PaCa-2 and HCT-116, respectively. IC_50_ values of UAH-4 were found to be >10µM for PC3, HEK-292, and MCF-7, while it showed a decent value of 4.9±0.12µM (IC_50_) against the A549 cell line. Based on the highest inhibitory activity and lowest IC_50_ data of UAH-4, the HCT-116 cancer cell line with the highest susceptibility among the tested cell lines was selected for further studies.

**Figure 4:**
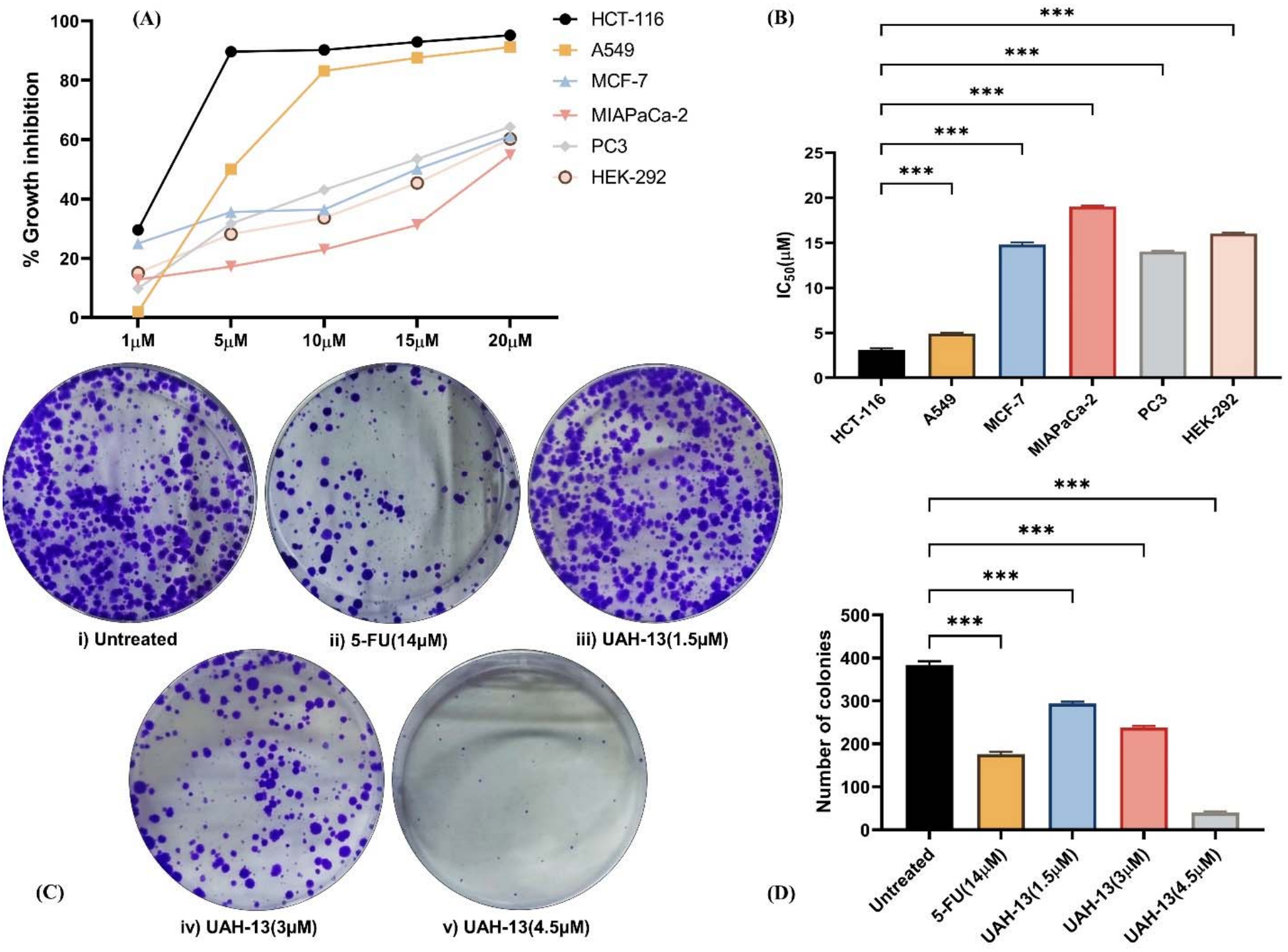
The figure represents percent growth inhibition (A) and IC_50_ (B) data of UAH-4 against various cancer cell lines whereas figure (C, D) illustrates colony assay data of UAH-4 against HCT-116 cancer cell line. Data is presented as mean ± standard deviation.

###### Colony formation assay

The reproductive viability of cells is demonstrated by their ability to form colonies, representing colony formation consisting of ≥50 cells originating from a single cell [27]. The clonogenic assay is a conservative technique employed to assess how chemotherapeutics affect reproductive viability through cell comparisons (treated with those left untreated). HCT-116 cells were first treated with test compounds, and after a suitable incubation period, the cluster of cells (colonies) were fixed, stained, and observed under an inverted phase-contrast microscope (Figure 4C). Colony counting was performed on photomicrographs using ImageJ software. The surviving proportion was significantly reduced in cells treated with positive control and UAH-4 compared to untreated cells, with better efficacy shown by UAH-4 at 4.5µM (Figure 4D).

###### Cell migration assay

For cancer invasion and metastasis, cell migration assay serves as an indicative factor. Therefore, anti-cancer drugs must possess the capability to hinder cell migration. The scratch assay, a widely employed *in vitro* technique, is utilized to evaluate cell migration. In this assay, cells were first scratched after attaining monolayer and further treated with test substances at various concentrations. Images of scratches at 0 hours and 48 hours were captured using a microscope (bright field) (Figure 5A). The analysis involved measuring the areas of these images with Image J software and measuring % cell migration utilizing specified formula. Treatment with positive control and UAH-4 resulted in a noteworthy reduction in % cell migration compared to the normal control (Figure 6A). These findings indicate that UAH-4 effectively impeded cell migration, suggesting potential implications in the fight against cancer metastasis.

**Figure 5:**
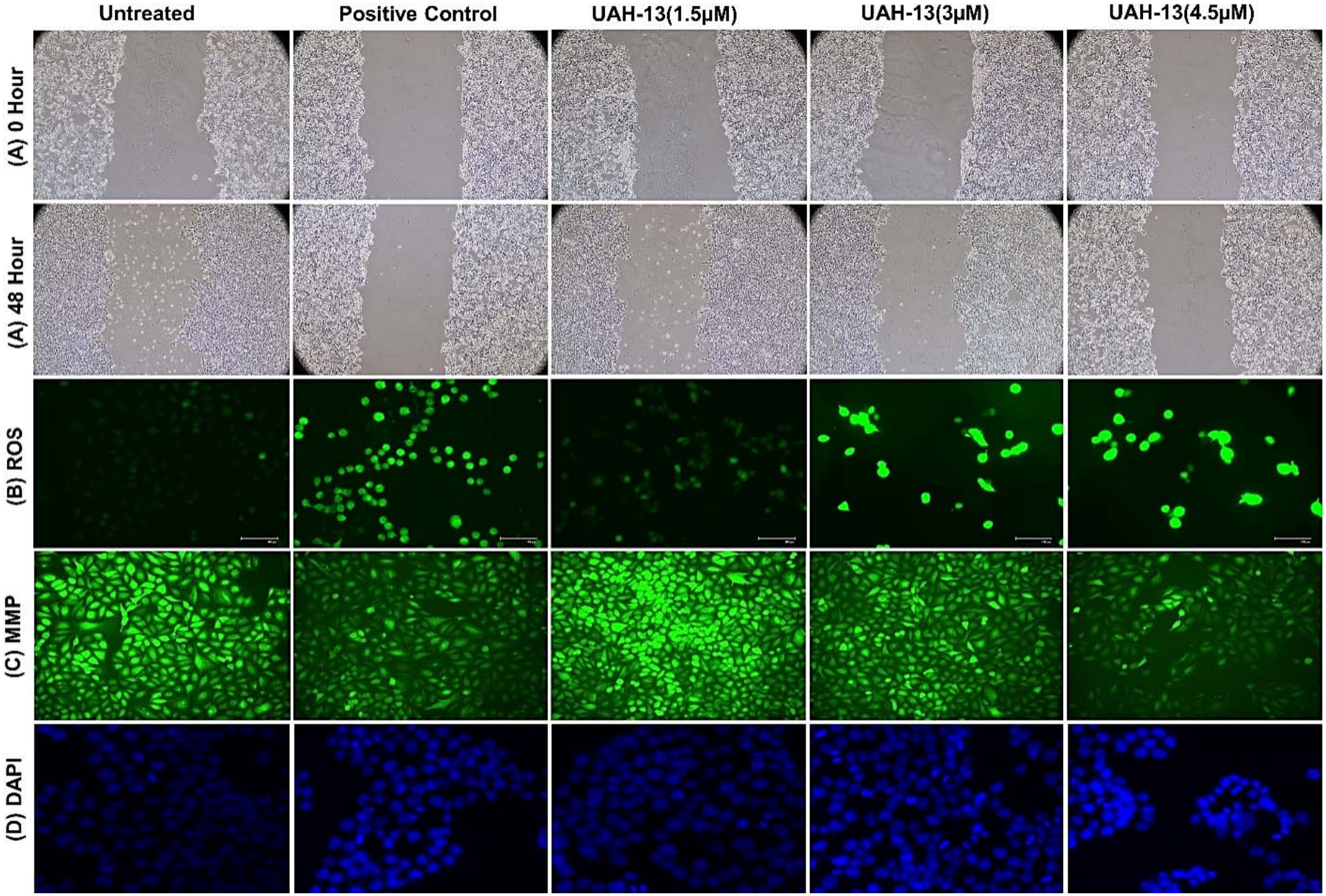
The figure depicts representative images of various *in vitro* assays employed to test anti-cancer activity of UAH-4 against HCT-116 cancer cell line. It involves cell migration assay (A), ROS assay (B), MMP assay (C), and DAPI assay (D).

**Figure 6:** The figure illustrates graphical data of *in vitro* cell migration assay in the form of percent cell migration (A) and the fluorescence intensity data of ROS assay (B), and MMP assay (C). In these assays the evaluation of UAH-4 potential as an anticancer compound was done against HCT-116 cancer cell line. Data is presented as mean ± standard deviation.

###### ROS Generation

ROS is a prominent indicator of programmed cell death (apoptosis) and play a crucial role in various biological functions. When ROS levels rise inside the cell, they damage essential cellular components, initiating apoptosis, cell cycle arrest, and senescence [28]. The assessment of ROS generation was done through the DCFDA assay, which relies on the deacetylation of DCFDA, transforming it into compounds of non-fluorescent nature. Upon exposure to ROS, these compounds undergo oxidation, leading to the formation of the highly fluorescent 2′,7′-dichlorofluorescein (DCF). To determine the ROS levels produced following treatment with test substances, cells were observed using a fluorescence microscope (Figure 5B), and the DCF fluorescence intensity was quantified using ImageJ (Figure 6B). The intensity of fluorescence is a quantitative method of ROS estimation in cancer cells. The results revealed a statistically significant increase in ROS production for cells treated with positive control and UAH-4 compared to the negative control. UAH-4 showed significant ROS generation in a dose-dependent manner, depicting its potential efficacy.

###### MMP loss

MMP serves as a crucial gauge of mitochondrial function, reflecting the overall well-being of the cell. A decline in MMP can trigger the discharge of pro-apoptotic elements from mitochondria into the cytosol, ultimately causing cell demise [29]. The buildup of Rh-123, a fluorescent dye (green), within mitochondria correlates with membrane potential. In HCT-116 cells following treatment, MMP was assessed through the fluorescence intensity measure of Rh-123. The results revealed a reduction in MMP for both the positive control and UAH-4 drug-treated cells, as depicted in Figure 5C. Also, the quantified fluorescence intensity using ImageJ (Figure 6C) demonstrated a significant decrease in MMP for both the positive control and UAH-4 compared to untreated cells. Notably, the efficacy of positive control and UAH-4 were comparable, indicating that the potency of UAH-4 to induce mitochondrial dysfunction and subsequent apoptosis.

###### DAPI staining

Apoptotic cells exhibit distinct morphological alterations, including the formation of apoptotic bodies, fragmentation of the nucleus, chromatin condensation, cell shrinkage, and fragmentation of DNA [31]. DAPI staining of cells is useful for distinguishing between normal and apoptotic cells. Following DAPI staining, cells were observed using the FLoid cell imaging station to assess the morphological alterations subsequent to drug administration. Control cells that were not treated exhibited an almost spherical morphology. Cells treated with UAH-4 exhibited chromatin condensation and the formation of apoptotic bodies, similar to those treated with positive control (Figure 3D). A concentration-dependent increase in the formation of apoptotic bodies by UAH-4 portrays a potential anti-proliferative effect.

###### Western Blotting

The experimental data showed that UAH-4 caused a reduction in MMP with a significant increase in ROS levels. Additionally, a concentration-dependent rise in apoptotic body formation and chromatin condensation in the treated cells was seen compared to their untreated counterparts. These changes indicate that the application of UAH-4 leads to a significant augmentation in apoptotic body formation, emphasizing its anti-proliferative impact. Therefore, Western blotting was performed to investigate the induction of apoptosis by UAH-4 in HCT-116 cells, focusing on Bcl-2, Bax, cytochrome c, caspase 3, and cleaved PARP. Bcl-2 and Bax proteins function in contrasting ways; Bcl-2 exerts anti-apoptotic effects by preserving mitochondrial homeostasis, while Bax triggers caspase signaling and promotes apoptosis by reducing mitochondrial permeability [30]. The Bax/Bcl-2 ratio typically serves as a crucial indicator of apoptosis. Furthermore, the initiation of caspase signaling serves as a crucial indicator of apoptosis triggered by mitochondria. Caspases, a group of proteases directed by cysteine and aspartate, play a key role in both initiating and carrying out apoptosis [32]. Among these caspases, caspase-3 emerges as the primary effector, playing a pivotal role in inducing distinct apoptotic alterations. It is closely linked with various other apoptotic mediators, including PARP and cytochrome-c [33]. PARP cleavage is a signal of cells undergoing apoptosis, leading to cellular disassembly. The findings of western blotting (Figure 7A) indicated that UAH-4 elevated the expression of pro-apoptotic Bax and cytochrome-c protein, decreased the levels of anti-apoptotic Bcl-2 protein, and induced the activation of caspase-3 in a concentration-dependent manner. Moreover, UAH-4 initiated the activation of the PARP protein, a widely recognized indicator of apoptosis. β-Actin was employed as the loading reference control. The expression level of proteins was quantified using ImageJ (Figure 7B). These findings imply that UAH-4 triggers the activation of caspase-3 in a dose-dependent fashion in HCT-116 cells and suggest that UAH-4 has substantial potential as an inducer of apoptosis.

**Figure 7:** Western blot analysis (A) and protein expression (B) of various proteins involved in apoptosis. Efficacy of UAH-4 was evaluated against HCT-116 cancer cell line using 5-FU as positive standard. Data is presented as mean ± standard deviation.

## Conclusion

In conclusion, this study introduces a novel derivative, UAH-4, as a potent anticancer agent against colorectal cancer cells. The compound exhibited notable cytotoxicity, hindered colony formation, and impeded cell migration. Mechanistically, UAH-4 induced ROS generation with mitochondrial dysfunction leads to apoptosis. Targeting key apoptotic proteins supports its potency as an apoptosis inducer. These findings can validate further investigation into UAH-4’s therapeutic potential and pave the way for the development of innovative strategies in cancer treatment.

## Credit authorship contribution statement

**Ekta Nehra:** Methodology, Investigation, Formal analysis, Writing – original draft, Writing – review & editing.; original draft, Writing – review & editing; **Manmeet Kour**: Methodology, Formal analysis; on; **Shashank Kumar Singh:** Conceptualization, Methodology, Supervision, Writing – review & editing, Resources, Project administration, Funding acquisition.

## Statement of Ethics

There is no ethical approval required in this study. Declaration of generative AI in scientific writing There is no AI used in scientific writing.

## Acknowledgement

The authors acknowledge the Director, CSIR-IIIM, Jammu for providing necessary support for carrying out this work. Author Ekta Nehra acknowledge the University Grant Commission for Senior Research Fellowship.

